# Evaluating Transferability and Robustness of Self-Supervised CNN-JEPA Representations for Medical Imaging

**DOI:** 10.64898/2026.12.15.774420

**Authors:** C Anjana, Prem Jagadeesan

## Abstract

Among recent self-supervised learning paradigms, Joint Embedding Predictive Architectures (JEPA) provide a latent-space approach to visual representation learning by predicting the representations of masked image regions from visible context, helping the model to capture high-level semantic structure. While this approach was originally designed for Vision Transformers, CNN-JEPA applies the same to convolutional neural networks, where the dense nature of the spatial grid makes masking and prediction of latents challenging. This work evaluates the transferability and robustness of representations learned by CNN-JEPA for medical image classification, using the publicly available COVID-19 Radiography Database for pretraining and downstream evaluation. CNN-JEPA pre-training is done on 14,814 chest X-rays images without labels, and evaluated using a frozen-encoder linear-probing protocol for four-class classification comprising COVID-19, Normal, Lung Opacity, and Viral Pneumonia. Representation stability is assessed under six controlled input-level perturbations: Gaussian noise, Gaussian blur, brightness variation, contrast variation, occlusion, and JPEG compression, using Centered Kernel Alignment (CKA), cosine similarity, neighbourhood overlap, and effective rank. The association between representation drift and accuracy degradation is further examined using Pearson correlation. CNN-JEPA achieves a held-out test accuracy of 87.89% (macro-F1 = 0.885), compared with 82.16% (macro-F1 = 0.835) obtained by a CNN-based masked autoencoder (CNN-MAE) reference baseline under the same frozen-backbone evaluation. Under input perturbations, CNN-JEPA representations remain largely preserved under several perturbation types, while others produce substantially greater representation drift and downstream performance degradation. Representation drift, measured as 1 −CKA, shows a strong positive association with accuracy degradation across the evaluated perturbations (*r* = 0.844). The findings indicate that CNN-JEPA learns transferable representations that demonstrate robustness to several simulated input perturbations representing potential variations in medical image acquisition and processing, making them a useful foundation for developing downstream medical imaging models.

## Introduction

Medical imaging has become an important area of application for deep learning, with convolutional neural networks (CNNs) achieving promising results in classification, detection, and segmentation tasks [1]. However, supervised approaches to medical image analysis rely heavily on labelled datasets, and preparing these datasets requires considerable time and effort from trained medical professionals, as accurate annotations often involve specialised clinical knowledge. The limited availability and high cost of expert annotations create an important challenge for developing scalable deep learning systems [2]. Recent advances in medical imaging demonstrate the expanding role of AI in predicting future disease risk. In November 2026, the U.S. Food and Drug Administration (FDA) granted 510(k) clearance to DeepHealth’s Mammo Risk, an AI-based tool that analyses 3D mammograms to estimate breast cancer risk over the following three to five years. This highlights the potential of AI to extend medical image analysis beyond the detection of existing abnormalities to the prediction of future disease risk [3].

Self-supervised learning (SSL) offers an alternative by allowing models to learn useful visual representations directly from unlabelled data, which can later be used for downstream tasks. Unlike supervised learning, where a model is trained using labels for a specific classification task, SSL uses a pretext objective to learn meaningful features from the available images. The quality of the learned representations can then be evaluated using downstream methods such as linear probing. In this approach, the pretrained encoder is kept frozen, while only a lightweight classifier is trained. Recent SSL approaches have explored several learning paradigms, including contrastive learning [4, 16], bootstrap-based learning [5], masked image modeling [6], and predictive latent-space learning [7, 8].

However, Joint Embedding Predictive Architectures (JEPAs) present an alternative method of representation learning where the algorithm learns representations through prediction of the latent representations instead of reconstruction of image pixels. I-JEPA [7] proposed this paradigm by learning to predict representations of regions of images which are unseen based on the visible regions. The key concept here is that by predicting in representation space, the encoder concentrates on useful semantic features. I-JEPA is also non-generative, so it needs no pixel decoder, and it also avoids the use of hand-crafted view augmentations, which can introduce domain-specific biases and may be difficult to design appropriately for medical images. An important feature of I-JEPA is its multi-block masking strategy. Here, the model predicts several large target regions using information from a single context region that contains spatially distributed information. This motivates the model to learn image-level characteristics rather than focus primarily on local texture characteristics. For training, an exponential moving average target encoder is used, and this aids in preventing representation collapse without any negative pairs. I-JEPA has also shown to be computationally efficient and scalable, exhibiting good linear probing and low-shot capabilities while outperforming pixel reconstruction techniques like MAE with lesser computational resources [7].

I-JEPA was designed for Vision Transformers, where an image is represented as a set of patch tokens that can be freely masked or retained. Convolutional networks operate over a dense spatial grid, which makes masking and latent prediction considerably harder to formulate [14]. CNN-JEPA [8] addresses this by introducing a sparse CNN encoder capable of handling masked inputs, a masking strategy that follows network downsampling, and a fully convolutional predictor based on depthwise separable convolutions, with the target encoder updated as an exponential moving average of the context encoder. While CNN-JEPA demonstrates the feasibility of JEPA-style learning with convolutional architectures on natural images, to the best of our knowledge it has not yet been applied to medical imaging. Existing SSL studies on chest radiographs have mainly relied on contrastive pretraining and have assessed representation quality almost exclusively through downstream classification accuracy [10, 11]. As a result, it remains unknown whether the representations learned by latent-space prediction transfer well to medical images, and whether they behave differently from those learned by pixel reconstruction.

Performance on clean test images also does not solely characterize the learned representation. The representation can be robust for the clean test images but may be significantly altered by changes in image quality. Hence, robustness on clean data does not necessarily mean robustness of the learned representation under practical imaging conditions [12]. This motivates the present study, which evaluates not only downstream classification performance but also how learned representations respond to changes in image quality. The chest X-rays provide an appropriate scenario to investigate this problem. The clinically relevant data may be distributed among the various anatomical segments, while image acquisition and processing may result in the introduction of noise, blurring, change in brightness/contrast, compression artifacts, and partial occlusion. Evaluating how representations respond to controlled input perturbations, and how far their internal structure shifts [13], can therefore provide information about robustness that classification accuracy does not.

In this work, we evaluate the goodness of representations learned by CNN-JEPA using unlabeled chest X-ray images and a frozen-encoder linear-probing framework on the COVID-19 Radiography Database [15], which contains four classes: COVID-19, Normal, Lung Opacity, and Viral Pneumonia. A CNN-based Masked Autoencoder (CNN-MAE) with an identical encoder architecture is used as a reference baseline, so that the pretraining objective is the only experimental variable. The study investigates three primary questions:

1. How transferable are the representations learned by CNN-JEPA to downstream chest X-ray classification under a frozen-encoder linear-probing protocol?
2. How robust are the learned CNN-JEPA representations to controlled input-level perturbations?
3. Is representation drift associated with degradation in downstream classification performance under the applied perturbations?

The main contribution of this work is to study the transferability and robustness of CNN-JEPA using a latent-predictive objective on chest radiographs. Beyond downstream accuracy, we assess transferability using a frozen-backbone linear probe, representation stability under six controlled input-level perturbations, and the relationship between representation drift and downstream accuracy loss. These aspects are evaluated against a reconstruction-based CNN-MAE baseline with an identical encoder architecture.

### Related Work

Self-supervised learning (SSL) has emerged as the dominant strategy for pretraining visual encoders when labelled data is scarce or costly to obtain, a constraint that is especially ubiquitous in medical imaging [10, 11]. Contrastive methods such as SimCLR [16] and MoCo [4] learn representations by treating augmented views of the same image as positive pairs and views of different images as negative pairs, relying on large batch sizes or a momentum-updated memory queue to supply sufficiently diverse negatives.

Non-contrastive, bootstrap-style methods such as BYOL [5] remove the dependence on negative pairs entirely, instead training an online encoder to match the output of a slowly-updated (EMA) target encoder given a differently augmented view of the same image, demonstrating that representation collapse can be avoided without explicit negatives. A separate family of masked-image-modeling methods, exemplified by Masked Autoencoders (MAE) [6], instead masks a large fraction of an image and trains an encoder-decoder pair to reconstruct the missing pixels directly, using pixel-level reconstruction error as the sole training signal. Across all three paradigms, representation quality is conventionally assessed through linear probing, in which the pretrained encoder is frozen and only a lightweight classification head is trained on top of it [4, 6, 16]; the protocol adopted throughout this study.

Joint Embedding Predictive Architectures (JEPAs) depart from both contrastive and pixel-reconstruction objectives by predicting representations in latent space instead. I-JEPA [7] formulates pretraining as the prediction of the latent representations of several target blocks from a visible context region, using an EMA-updated target encoder to supply the training signal, without relying on handcrafted data augmentations or pixel-level reconstruction. This formulation is naturally suited to Vision Transformers [9], where an image is represented as a set of independent patch tokens that can be freely masked or retained [6, 7]. Convolutional networks do not share this property, since they operate over a dense spatial grid rather than a token set, making masking and predicting from a partially visible feature map considerably harder to define [14]. CNN-JEPA [8]addresses this by introducing a sparse convolutional context encoder that re-applies a downsampled binary mask after every convolutional block, preventing masked regions from leaking information through kernel overlap at mask boundaries, together with a fully convolutional predictor and a masking strategy that hides a single contiguous region of the feature map rather than scattered patches. Using a ResNet-50 backbone, CNN-JEPA [8] was shown to outperform ViT-based I-JEPA on ImageNet-100 under linear evaluation while training faster than comparable CNN-based SSL baselines, approaching the accuracy of SimCLR [16], BYOL [5], and VICReg [17] without a separate projector network. The present work adapts this formulation, the sparse context/target encoder pair, the learnable mask token, and the convolutional predictor to a compact five-stage encoder trained on chest X-ray images.

Several studies have applied contrastive SSL directly to chest radiographs. MoCo-CXR [10]adapts Momentum Contrast to CheXpert chest X-rays and shows that MoCo-pretrained representations transfer better to pleural-effusion detection than ImageNet-initialised models, particularly when labelled data is limited. Azizi et al. [11] similarly show that combining ImageNet-pretrained initialisation with SimCLR-style contrastive pretraining improves downstream dermatology and chest X-ray classification. These studies establish that SSL pretraining is beneficial for chest radiograph interpretation, but they evaluate representation quality almost exclusively through downstream classification accuracy. To the best of our knowledge, latent-predictive (JEPA-style) pretraining has not been evaluated on chest radiographs, and no prior work has examined the goodness of the learned representations, particularly whether representations learned through a predictive objective differ in robustness, rather than just accuracy, from those learned through a reconstruction-based objective in this domain.

A separate line of work argues that downstream accuracy alone is an incomplete measure of representation quality, since a model may classify clean inputs well while its internal representations shift substantially under realistic distribution shift. Hendrycks and Dietterich [12] formalised this concern for natural images with the ImageNet-C/P benchmarks, applying common corruptions such as noise, blur, and compression artefacts to systematically measure classifier robustness; corruption families that closely mirror the input-level perturbations (Gaussian noise, blur, brightness/contrast shift, occlusion, JPEG compression) used in this work to probe chest X-ray representations. Beyond accuracy-based robustness measures, Centered Kernel Alignment (CKA) [13] was proposed as a similarity index for directly comparing the internal representations of two networks (or of one network under two different inputs), and has since become a standard tool for quantifying how much a representation space is disturbed by a given intervention, independent of any downstream classifier. This work adopts CKA, together with instance-wise cosine similarity, neighbourhood overlap, and effective rank [18], to quantify representation drift under input-level perturbation, and relates that drift to downstream accuracy loss; extending accuracy-focused medical-imaging SSL evaluations and corruption-robustness benchmarks developed for natural images to the comparison of predictive and reconstructive self-supervised objectives on chest radiographs.

## Materials and methods

The experimental framework evaluates the transferability and robustness of representations learned by CNN-JEPA, compared against those learned by a CNN-based Masked Autoencoder (CNN-MAE), through four stages: transferability analysis, robustness analysis, representation analysis, and representation–accuracy correlation analysis. Both methods share an identical convolutional encoder configuration, isolating the self-supervised objective as the only experimental variable. The pipeline begins with self-supervised pretraining on unlabeled training images, followed by frozen-backbone linear probing [4, 6, 16] to establish transferability. Robustness is then examined by systematically perturbing the input chest X-ray images [12] while the pretrained encoder remains unchanged, and the resulting perturbed embeddings are compared with their clean counterparts using linear CKA [13], instance-wise cosine similarity, neighbourhood overlap, and effective rank. Finally, representation drift; defined as the complement of CKA similarity; is related to robustness loss, measured as the decrease in Top-1 classification accuracy, via Pearson’s correlation coefficient computed across the six input-level perturbation families.

### Dataset and preprocessing

Chest X-ray images from the COVID-19 Radiography Database [15] (Table 1) are converted to grayscale, resized to 224 × 224, and scaled to [0, 1] with no further intensity normalisation. The data are split 70/15/15 (train/val/test) per class with a fixed seed, giving 14,814 / 3,172 / 3,179 images. Class imbalance during supervised (linear-probe) training is handled with inverse-frequency class weights *w*_*c*_ = *N/*(*K* · *n*_*c*_), where *N* = 21,165 is the total number of images in the dataset, *K* = 4 classes, and *n*_*c*_ is the number of images in class *c* (3,616 COVID-19; 6,012 Lung Opacity; 10,192 Normal; 1,345 Viral Pneumonia). The resulting weights are 1.463 (COVID), 0.880 (Lung Opacity), 0.519 (Normal), and 3.934 (Viral Pneumonia). They are computed from full-dataset class frequencies rather than from the training split alone; because the split is stratified, the training-split weights are almost identical (3.936 for Viral Pneumonia, and equal to three decimals for the other classes). The weights affect only the supervised linear probe, not self-supervised pretraining.

**Table 1.**
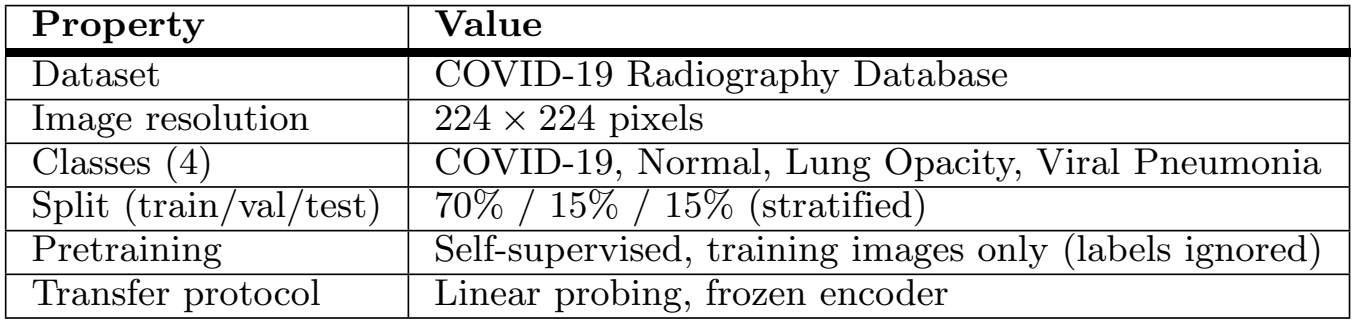
Dataset summary.

| **Property** | **Value** |
|---|---|
| Dataset | COVID-19 Radiography Database |
| Image resolution | 224 × 224 pixels |
| Classes (4) | COVID-19, Normal, Lung Opacity, Viral Pneumonia |
| Split (train/val/test) | 70% / 15% / 15% (stratified) |
| Pretraining | Self-supervised, training images only (labels ignored) |
| Transfer protocol | Linear probing, frozen encoder |

### CNN-JEPA algorithm

#### Overview

CNN-JEPA [8] adapts the Joint Embedding Predictive Architecture of I-JEPA [7] to convolutional networks: rather than reconstructing pixels as in masked autoencoders [6], a predictor estimates the latent representation of masked image regions from the visible context, so that the encoder is trained to capture high-level semantic structure. The implementation follows the CNN-JEPA design [8], with a sparse context encoder, an EMA target encoder, a fully convolutional predictor, and a single contiguous masking block, adapted to a compact five-stage backbone(S1 Fig); the overall pretraining pipeline is shown in (Fig 1); full equations are given in S1 Text.

**Fig 1.**
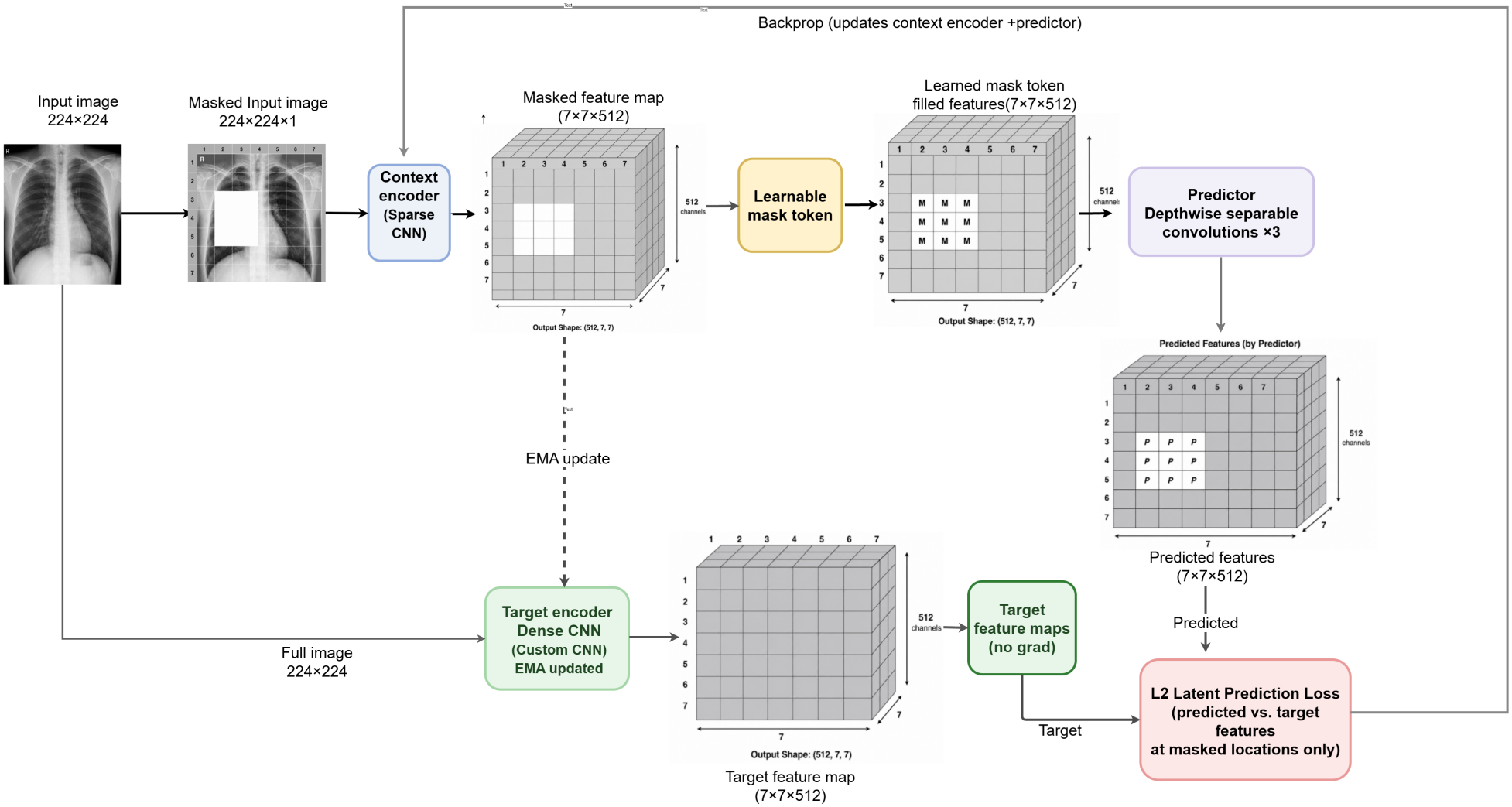
CNN-JEPA pretraining pipeline. A sparse context encoder processes the masked chest X-ray, a learnable mask token fills the hidden locations of the feature map, and a fully convolutional predictor estimates the target features at those locations; the target encoder, an EMA copy of the context encoder, processes the unmasked image and provides the prediction targets. Only the context encoder is retained after pretraining.

#### Context and target encoders

The framework maintains a trainable context encoder *f*_*θ*_, which processes the masked input, and a target encoder *f*_*θ′*_, which processes the corresponding unmasked input; both are architecturally identical and identically initialised. Following CNN-JEPA [8], the context encoder uses a sparse convolutional network in which the downsampled binary mask is reapplied after each convolutional block. This keeps the masked locations at zero throughout the encoding process and prevents information from neighbouring regions from entering those locations through convolutional operations. Following the momentum-encoder strategy of MoCo [4], BYOL [5], and I-JEPA [7], the target encoder uses ordinary convolutions, receives no gradients, and is updated only as an exponential moving average (EMA) of the context encoder, *θ*^′^ ←*mθ*^′^ + (1 −*m*)*θ*, with *m* annealed linearly from 0.99 to 0.999; this asymmetry between the two branches helps avoid the trivial collapsed solution [5, 7]. The shared context encoder backbone has five stages (ten residual ConvBlocks, each with two 3 × 3 convolutions, BN, ReLU, and a matching-dimension shortcut), reducing resolution from 224 × 224 to 7 × 7 while increasing channels 1 →32 →64 →128 →256 →512, giving an 11,179,008-parameter encoder and a (*B*, 512, 7, 7) feature map; sparse context encoder workflow is explained in S1 Fig.

#### Predictor

A lightweight fully convolutional predictor (three 3 × 3 convolutions at fixed width 512) [8] works entirely in feature space and predicts the target encoder’s representation at hidden locations, given the context feature map filled with mask tokens [7], and it is dropped after the pre-training so that only the context encoder can be used in the downstream.

#### Mask token and masking strategy

As in MAE [6] and I-JEPA [7], a single learnable mask-token vector *t* ∈ ℝ^512^ replaces the encoder’s zeroed output at hidden locations before the feature map reaches the predictor. Following CNN-JEPA [8], masking hides one contiguous rectangular block of the 7 × 7 feature grid per image rather than scattered patches, forcing the model to infer structure over a contiguous region; this reflects the observation [14] that effective masking in convolutional networks depends on the backbone and masking strategy. The default configuration (block sides drawn from 4, 5 cells) has an empirical mean masked area of 41.9%, measured over 500 sampled masks, and was retained based on the preliminary sensitivity sweep reported in Results.

#### JEPA pretraining objective

Pretraining runs for 50 epochs on the unlabeled training split using AdamW (learning rate 3 × 10^−4^, weight decay 5 × 10^−3^, batch size 32, gradient-norm clipping at 0.3). As in I-JEPA [7], the loss is the normalised squared error between *l*_2_-normalised predicted and target features at hidden positions Ω_*h*_,

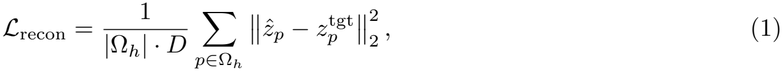

A variance term on the target features, *L*_var_ = ReLU(1 − std_batch_(*z*^tgt^)), is added with weight *λ*_var_ = 0.02, giving *L*_JEPA_ = *L*_recon_ + *λ*_var_*L*_var_. Because the target encoder receives no gradients, *L*_var_ does not back-propagate into the context encoder, predictor, or mask token in our implementation; it therefore acts as a monitor of target-feature spread rather than as a regulariser. Collapse avoidance relies on the EMA target encoder and the stop-gradient asymmetry [5, 7].

#### CNN-MAE reference baseline

To isolate the effect of the pretraining objective, a CNN-based masked autoencoder [6] shares the same sparse encoder, masking scheme, mask token, and optimisation settings, but uses a single encoder (no EMA target, no variance term) and a lightweight decoder (five transposed-convolution stages, 512 → 256 → 128 → 64 → 32 → 32, each with BN+ReLU, then a final 3 × 3 sigmoid convolution) that reconstructs pixels, minimising mean squared error only over masked pixels Ω_*c*_:

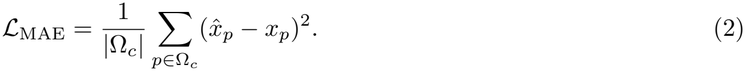

### Evaluation framework

Both approaches utilize the same encoder, the same masking procedure, and the same optimisation method; thus, the self-supervised objective is the sole variable in the experiment. The framework evaluates four axes: the ability to transfer knowledge (frozen-backbone linear probing [4, 6, 16]), resistance to perturbations at the input level [12], representation stability (CKA [13] and complementary similarity measures), and the correlation between representation drift and accuracy loss across six perturbation families.

### Transferability: linear-probing protocol

Following the standard linear-evaluation protocol used for SSL encoders [4, 6, 16], the pretrained encoder is frozen (eval mode, no gradient) and its final feature map is global-average-pooled to a 512-d vector, followed by a linear classifier (Fig 2),

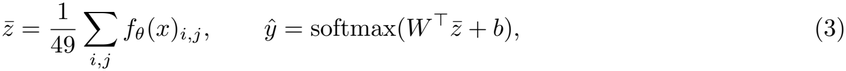

**Fig 2.**
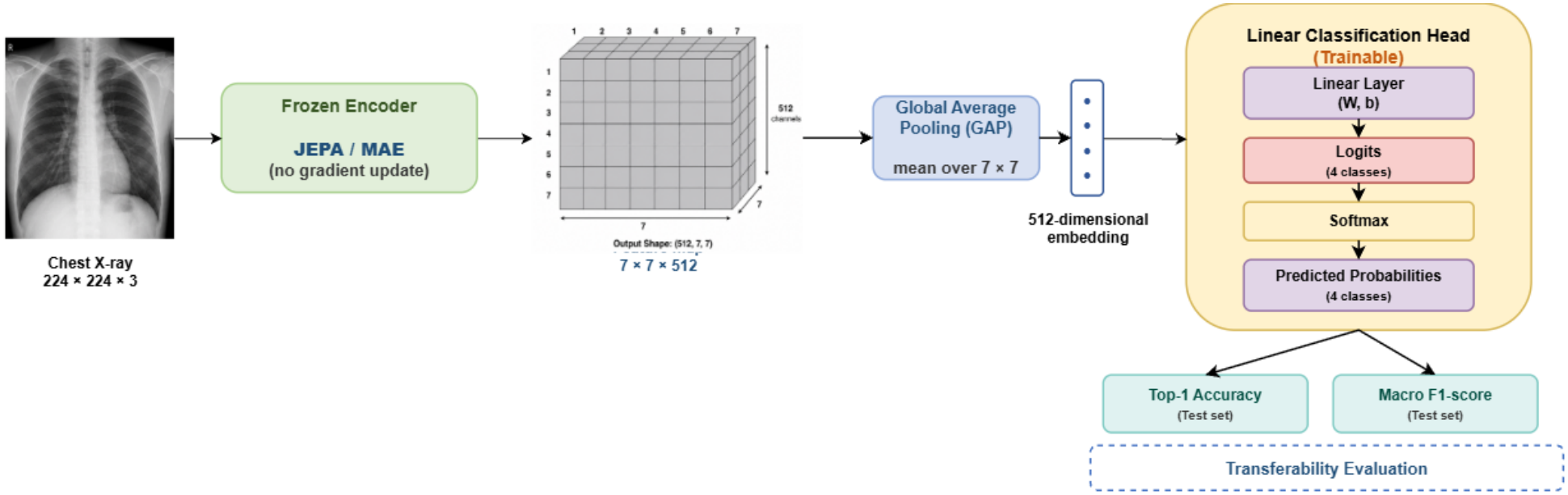
Transferability analysis: linear-probe pipeline. The pretrained encoder is frozen, its final feature map is global-average-pooled to a 512-d vector, and only the linear classifier is trained on the labeled training data; the checkpoint with the highest validation accuracy is used for evaluation on the holdout test set.

where *W* ∈ ℝ^512×*K*^ and *b* ∈ ℝ^*K*^ are the trainable weights and bias, and *ŷ* ∈ ℝ^*K*^ is the vector of predicted class probabilities. Only *W, b* are trained, with class-weighted cross-entropy and AdamW (learning rate 1 × 10^−3^, weight decay 1× 10^−4^) for 30 epochs; the checkpoint with highest validation accuracy is retained for all downstream robustness and representation analyses. Performance is reported as Top-1 accuracy and macro-F1 on the held-out test set. Accuracy under perturbation family *k* at severity *l* is

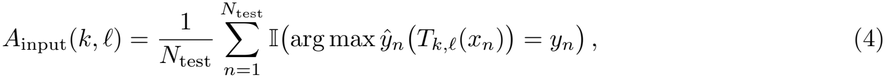

where *N*_test_ is the number of test images, *x*_*n*_ and *y*_*n*_ are the *n*-th test image and its true label, *ŷ*_*n*_(·) is the probability vector predicted for it, *T*_*k,l*_ is the perturbation of family *k* at severity *l*, and I(·) is the indicator function (1 if the condition holds, 0 otherwise). Degradations model sensor noise, patient motion, illumination change, compression, and occlusion; the same frozen encoder is used, so changes stem only from the input.

### Robustness: input-level perturbation protocol

Following the common-corruption benchmarking approach of Hendrycks and Dietterich [12], six perturbation families simulate degradations from acquisition, storage, and transmission (Table 2), each applied at multiple calibrated severities to the frozen encoder used in linear probing, so any change in behaviour is attributable solely to the input. Top-1 accuracy is measured at every severity level, producing an accuracy–severity curve per family. For the representation analysis below, one representative severity per family is used to generate perturbed embeddings from up to 1,000 validation images: *σ* = 0.10 (Gaussian noise), kernel size 7 (blur), *α* = 1.30 (brightness and contrast), 25% occlusion, and JPEG quality *Q* = 40.

**Table 2.** Input-level perturbations used to evaluate robustness. The representative severity used for the representation and correlation analyses is indicated in bold.

| **Perturbation** | **Formulation** | **Severity levels** |
|---|---|---|
| Gaussian noise | *I*′ = *I* + 𝒩(0, *σ*<sup>2</sup>) | *σ* = {0.05, **0.10**, 0.20} |
| Gaussian blur | *I*′ = *G* ∗ *I* | kernel = {3, **7**, 11} |
| Brightness | *I*′ = *αI* | *α* = {0.70, **1.30**} |
| Contrast | *I*′ = *α*(*I* − *µ*) + *µ* | *α* = {0.70, **1.30**} |
| Occlusion | *I*′ = *I* ⊙ *M* | area = {10%, **25**%, 40%} |
| JPEG compression | encode/decode | *Q* = {80, **40**, 10} |

### Representation analysis

Four complementary measures compare clean and perturbed embedding sets (up to *N* = 1,000 validation samples, *S*_*x*_,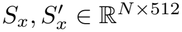, whose *n*-th rows *s*_*x,n*_ and 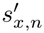are the clean and perturbed embeddings of sample *n*), capturing global and local changes in the learned feature space (Fig 3).

**Fig 3.**
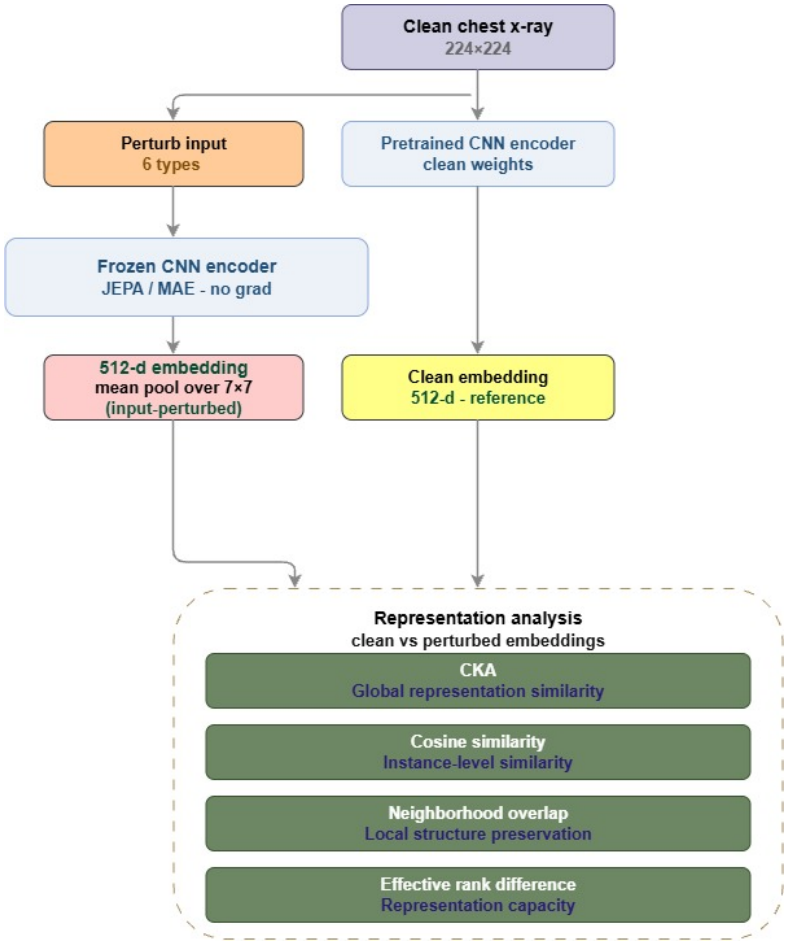
Representation analysis pipeline. Clean and noisy images are fed through the same frozen encoder, and their embeddings are compared using CKA, cosine similarity, neighborhood overlap, and effective rank.

**Centered Kernel Alignment (CKA)** [13] measures global similarity between the clean and perturbed representation spaces via the normalised Hilbert–Schmidt Independence Criterion (HSIC) between linear kernels 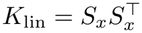 and 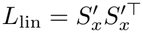, using the biased HSIC estimator:

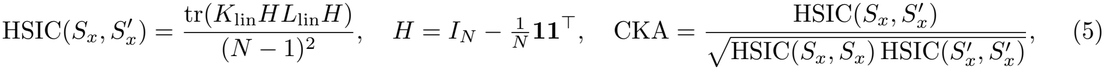

where tr(·) is the matrix trace, *I*_*N*_ is the *N* × *N* identity matrix, **1** is the all-ones vector of length *N*, and *H* is the centring matrix. CKA is invariant to isotropic scaling and orthogonal transformations, and values near 1 indicate a well-preserved global structure.

**Cosine similarity** evaluates instance-level stability, i.e. whether each sample’s feature direction is preserved after perturbation, and is summarised by its mean and standard deviation across samples:

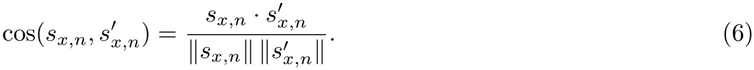

**Neighbourhood overlap** measures how many of a sample’s *k* nearest neighbours in the clean embedding space are retained in the perturbed space (Euclidean distance, query sample excluded), capturing local geometric preservation that a global measure such as CKA can miss; values near 0 mean neighbours are lost even when CKA stays high:

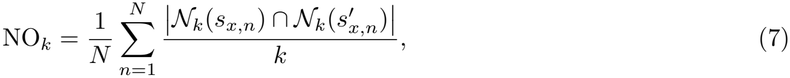

where *k* = 10 is the neighbourhood size and *N*_*k*_(*s*) is the set of the *k* nearest neighbours of embedding *s* within its own (clean or perturbed) embedding set.

**Effective rank** [18] quantifies the intrinsic dimensionality of an embedding set from the entropy of its covariance-matrix eigenvalue distribution. It is computed from the eigenvalues *σ*_1_, …, *σ*_*D*_ of the mean-centred 512 × 512 covariance matrix (*D* = 512, so the maximum is 512) for the clean and perturbed sets:

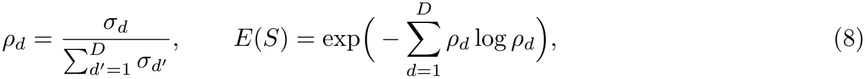

where *ρ*_*d*_ is the normalised eigenvalue (a probability distribution over dimensions) and *E*(*S*) is the effective rank of embedding set *S*. The effective-rank delta 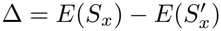 indicates whether a perturbation collapses (Δ *>* 0, a large positive value meaning collapse onto fewer dimensions) or expands (Δ *<* 0) representation dimensionality.

### Representation–accuracy correlation analysis

For each of the six perturbation families *k* = 1, …, 6, the representation drift is Δ_drift,*k*_ = 1 − CKA(*S*_*x*_,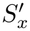) and the downstream degradation is Δ_acc,*k*_ = *A*_clean_ − *A*_pert,*k*_ (Top-1 accuracy drop), where *A*_clean_ is the Top-1 accuracy on clean inputs and *A*_pert,*k*_ is the accuracy at the representative severity of family *k*. Note that the two quantities are computed on different data: representation drift is computed from clean and perturbed embeddings of up to 1,000 validation images (the noise draw is unseeded, and the occlusion positions are reseeded on every call and so repeat across batches), whereas the accuracy drop is computed on the full held-out test set (3,179 images) at the same representative severity. The correlation should therefore be read as an association across perturbation families rather than a per-image relationship. Following the use of CKA as a representation-similarity index [13], Pearson’s correlation coefficient is computed across the six input-level perturbation families, for each method separately:

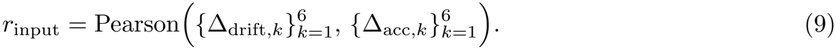

A positive Δ_acc_ means degradation of performance, and a positive correlation imply more representation drift with more loss of accuracy downstream; a weak or near-zero *r*_input_ would mean that similarity change is not associated with accuracy loss.

## Results

Results from the experiments performed on CNN-JEPA and CNN-MAE are provided in this section. The experiment was carried out to analyze transferability of learned representations, their stability with respect to controlled input perturbations, and the link between representation drift and classification accuracy. In order to provide a comparable comparison, both models were pretrained within the same set of experimental conditions. CNN-JEPA [8] and CNN-MAE [6] were pretrained for 50 epochs on the COVID-19 Radiography Database [15] training split (*n* = 14,814), using identical hyperparameters and the fixed 70/15/15 split (14,814/3,172/3,179 train/val/test). JEPA pretraining required 537.3 s and MAE 670.2 s on a single CUDA-enabled GPU.

### Masking-ratio sensitivity

Because the masking ratio is a critical design choice in latent-space predictive pretraining; it must withhold enough information to make the pretraining task non-trivial while leaving sufficient context for prediction [7] and prior work indicates this behaviour can be architecture-dependent for masked convolutional models [14], a preliminary sweep over three masking configurations (empirical mean masked area of 25.6%, 41.9%, and 51.0%, each measured over sampled masks) was conducted before fixing the configuration used elsewhere in this study (Table 3). JEPA test accuracy was largely insensitive to the masking ratio (87.10–87.89%, Δ = 0.79 points), whereas MAE accuracy decreased monotonically with increasing occlusion (83.08% to 79.93%, Δ = 3.15 points), consistent with pixel-level reconstruction becoming harder as more of the image is hidden. The 41.9% configuration, which gave the highest JEPA test accuracy and macro-F1, was adopted as the default masking ratio for all subsequent experiments. Because this choice was informed by test-set results, the sweep should be regarded as exploratory.

**Table 3.** Sensitivity of pretraining outcomes to masking ratio.

| **Empirical mean masked area** | **Method** | **Test Acc. (%)** | **Macro-F1** |
|---|---|---|---|
| 25.6% | JEPA | 87.23 | 0.877 |
| 25.6% | MAE | 83.08 | 0.836 |
| 41.9% | JEPA | 87.89 | 0.885 |
| 41.9% | MAE | 82.16 | 0.835 |
| 51.0% | JEPA | 87.10 | 0.883 |
| 51.0% | MAE | 79.93 | 0.810 |

### Transferability results

Table 4 reports linear-probe validation accuracy (linear-evaluation protocol as in [6, 8]), held-out test accuracy, and macro-F1 for both methods. CNN-JEPA outperforms CNN-MAE by 5.77 points in best probe validation accuracy, 5.73 points in test accuracy, and 0.050 macro-F1. Per-class precision/recall/F1 on the clean test set (S2 Table) show CNN-JEPA ahead of CNN-MAE on every class, most notably COVID-19 (F1 0.880 vs. 0.807). Test-set confusion matrices for both methods across the four diagnostic classes are shown in Fig 4.

**Table 4.** Linear-probe transferability results with frozen encoder.

| **Method** | **Probe Val. Acc. (%)** | **Test Acc. (%)** | **Macro-F1** |
|---|---|---|---|
| CNN-JEPA | 89.06 | 87.89 | 0.885 |
| CNN-MAE | 83.29 | 82.16 | 0.835 |

**Fig 4.**
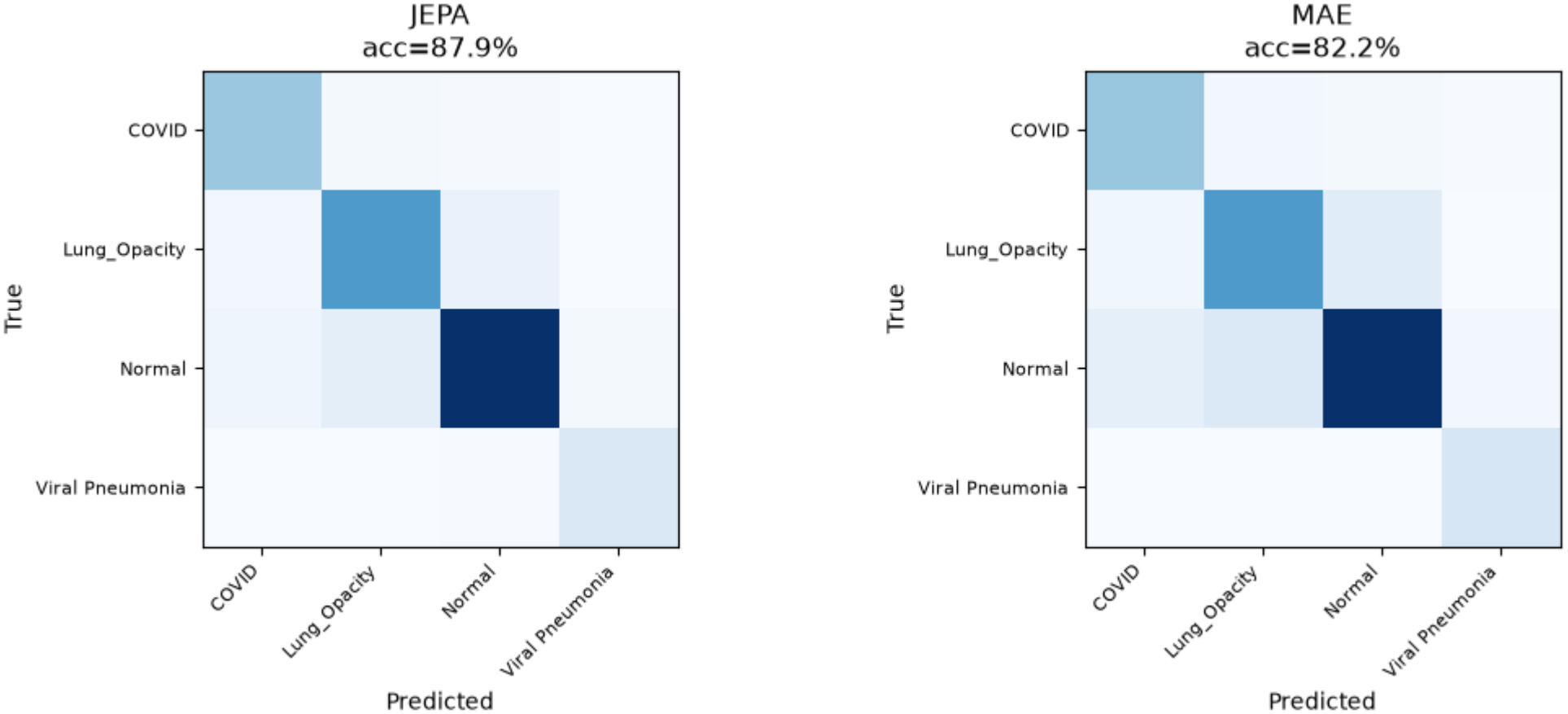
Confusion matrices. Test-set confusion matrices for CNN-JEPA and CNN-MAE across the four diagnostic classes.

### Robustness results: input-level perturbation

Table 5 reports Top-1 test accuracy at each severity level for the six corruption families [12] (accuracy–severity curves in Fig 5). CNN-JEPA retains higher accuracy than CNN-MAE under brightness, contrast, and occlusion at every severity, and under JPEG compression at Q = 80 and 40 (CNN-MAE leads at Q = 10). Under Gaussian blur the two encoders are comparable at kernel size 3 (80.3% vs. 80.0%), but CNN-JEPA degrades much faster at kernel sizes 7 and 11 (52.2% and 26.9% vs. 75.0% and 70.0%). Under Gaussian noise both methods degrade sharply, and the ordering reverses with severity: CNN-MAE is more accurate at the lowest noise level (*σ* = 0.05: 55.7% vs. 29.1%) while CNN-JEPA becomes comparatively more accurate at the highest level (*σ* = 0.20: 48.9% vs. 21.5%), indicating that Gaussian-noise robustness does not follow a uniform ordering between the two methods across severities. Because CNN-JEPA’s accuracy under noise does not decrease monotonically with *σ* and both encoders remain far below their clean accuracy at every noise levels, so this ordering should be interpreted cautiously.

**Table 5.** Top-1 test accuracy (%) under input-level perturbations.

| **Perturbation** | **CNN-JEPA Acc. (%)** | **CNN-MAE Acc. (%)** |
|---|---|---|
| Gaussian noise (*σ* = 0.05/0.10/0.20) | 29.1 / 32.4 / 48.9 | 55.7 / 33.4 / 21.5 |
| Gaussian blur (*k* = 3/7/11) | 80.3 / 52.2 / 26.9 | 80.0 / 75.0 / 70.0 |
| Brightness (*α* = 0.70/1.30) | 75.9 / 79.5 | 60.5 / 29.2 |
| Contrast (*α* = 0.70/1.30) | 74.7 / 87.4 | 56.0 / 65.3 |
| Occlusion (10%/25%/40%) | 79.2 / 54.0 / 34.2 | 60.2 / 41.6 / 33.0 |
| JPEG (*Q* = 80/40/10) | 87.5 / 86.5 / 69.5 | 82.1 / 82.1 / 74.1 |

**Fig 5.**
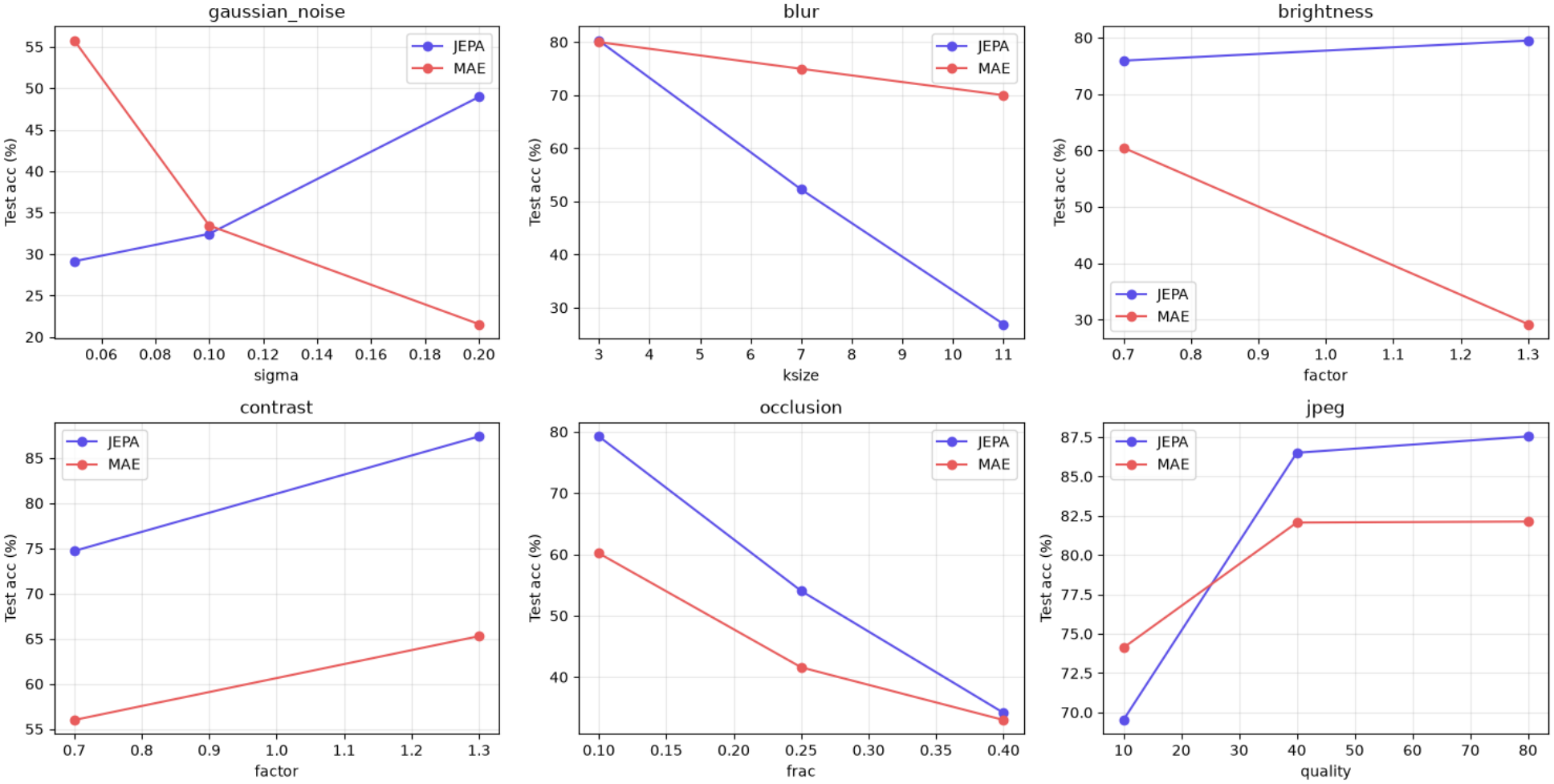
Accuracy vs. severity. Accuracy–severity curves for all six input-perturbation families, CNN-JEPA vs. CNN-MAE.

### Representation analysis results

CKA, mean cosine similarity, effective-rank delta, and neighbourhood overlap at the representative severity for each family are summarised in S3 Table (Fig 6 shows CKA by family). For CNN-JEPA, Gaussian noise and occlusion cause the largest global structural change (CKA 0.55 and 0.85), and for CNN-MAE the lowest CKA values occur under Gaussian noise, brightness, and occlusion (0.68, 0.75, and 0.79). These perturbations also produce the lowest neighbourhood overlap, indicating the largest local disruption. JPEG compression is the most benign perturbation for both methods (CKA *>* 0.99), and blur is also benign (CKA 0.93 for CNN-JEPA and 0.99 for CNN-MAE). Notably, CNN-MAE shows a smaller CKA drop than CNN-JEPA under Gaussian noise (0.6817 vs. 0.5509) even though the two encoders reach similar accuracy at *σ* = 0.10 (33.4% and 32.4%), indicating that global embedding-space similarity alone does not fully explain the accuracy differences in Table 5.

**Fig 6.**
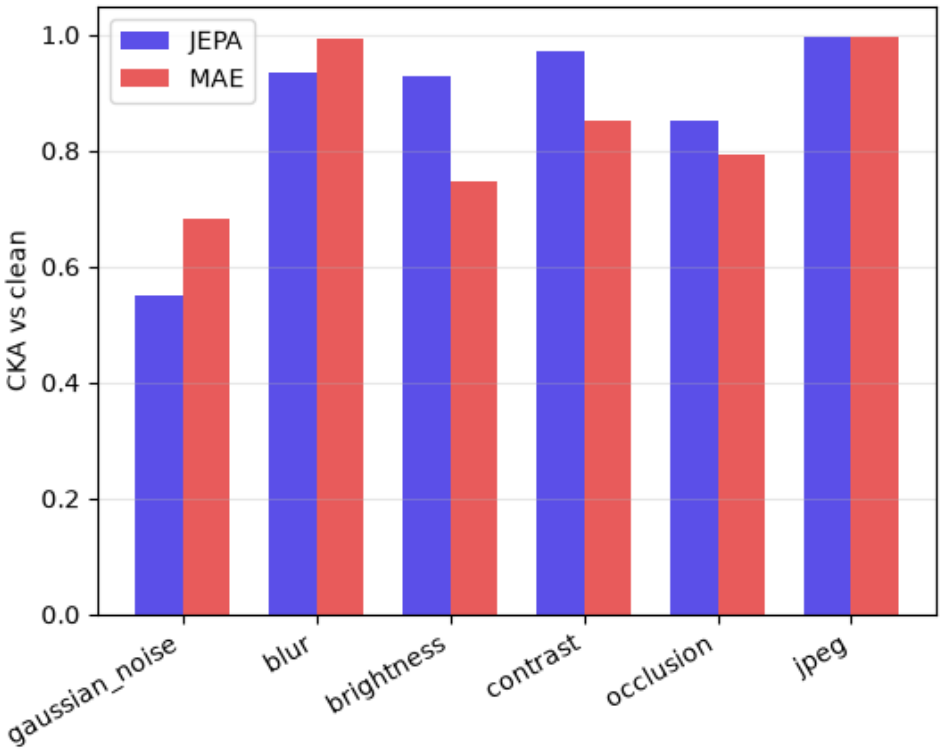
CKA summary. CKA summary bar charts by input-perturbation family.

Gaussian noise produces the largest representation drift (lowest CKA) for both encoders, together with a severe accuracy drop at *σ* = 0.10, and is used as a qualitative case study (PCA and t-SNE, perplexity 30, of clean vs. perturbed embeddings; Fig 7, top for CNN-JEPA and bottom for CNN-MAE). For CNN-JEPA, perturbed embeddings converge to form a tightly clustered, relatively class-agnostic space independent of the clean manifold, consistent with its larger difference in the effective rank delta due to noise (+26.84 vs. +8.54 for CNN-MAE; in S3 Table), implying an abrupt transition to an out-of-distribution subspace where any class discrimination structure is largely lost. For MAE, perturbed embeddings instead trace a continuous gradient extending outward from the clean cluster, with more visible class grouping retained in the *t*-SNE projection; a qualitatively smoother, more monotonic degradation that a scalar similarity measure such as CKA can track more consistently, plausibly explaining the stronger drift–accuracy correlation observed for MAE.

**Fig 7.**
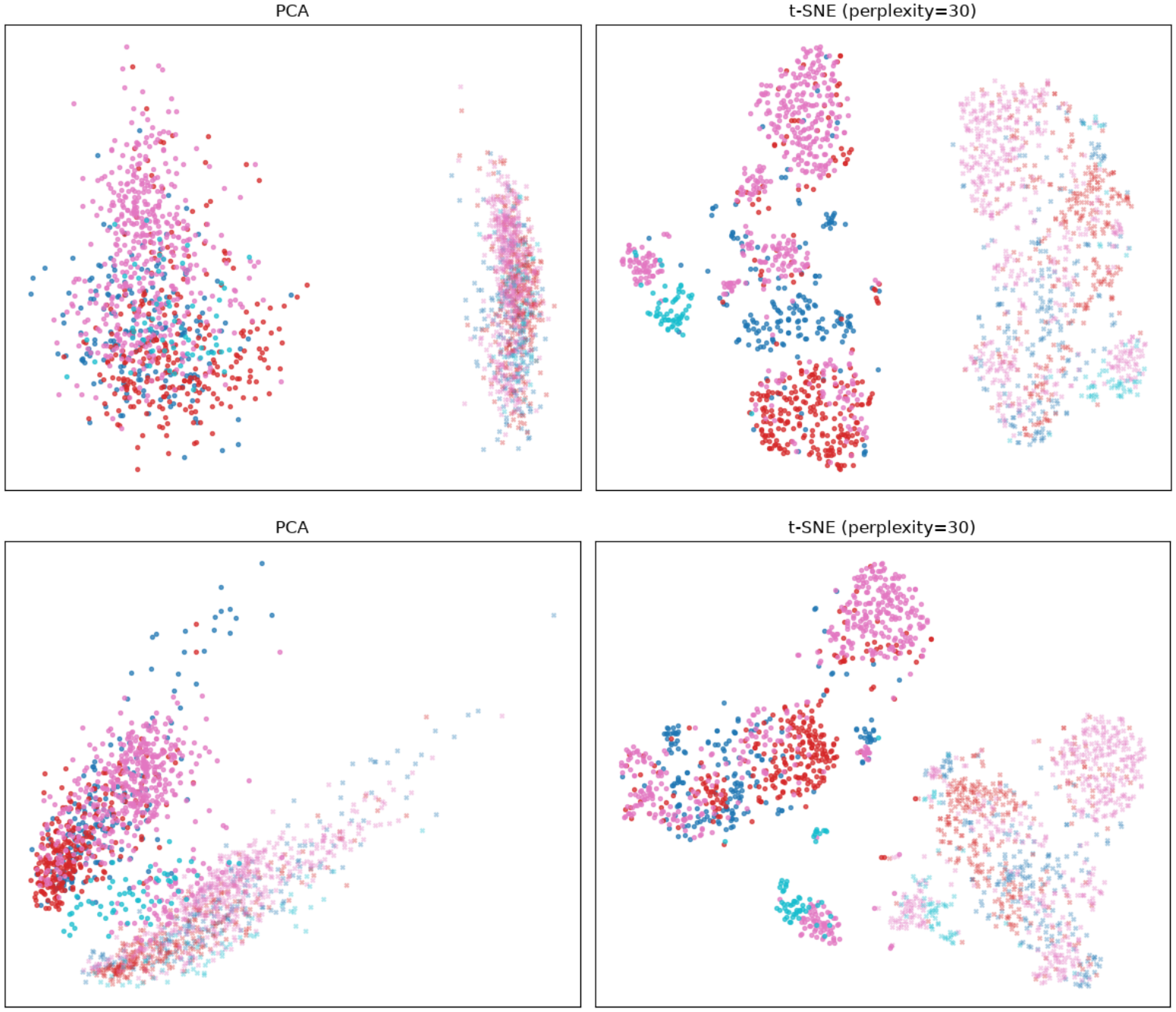
CNN-JEPA (top) and CNN-MAE (bottom) embeddings. Clean (circles) versus Gaussian-noise-perturbed (crosses) embeddings, PCA and *t*-SNE (perplexity 30); colour denotes class label.

### Representation–accuracy correlation results

Table 6 reports the Pearson correlation between representation drift (1 − CKA) and accuracy drop across the six perturbation families for each method; Fig 8 shows the underlying scatter. Both correlations are positive : the higher 1 − CKA, the higher the loss of downstream accuracy for both encoders. The correlation between MAE and the loss is almost linear and well-clustered (*r* = 0.949), indicating that its representation drift is a highly reliable predictor of downstream loss. CNN-JEPA shows a somewhat weaker, though still strong, correlation (*r* = 0.844), with greater scatter; most notably for blur and occlusion, which produce disproportionately large accuracy drops relative to their measured drift implying that not all perturbations disturb its semantically-oriented representations in a way that is proportionally reflected in raw feature-space similarity. Each correlation is computed over six perturbation families and should therefore be treated as descriptive.

**Table 6.**
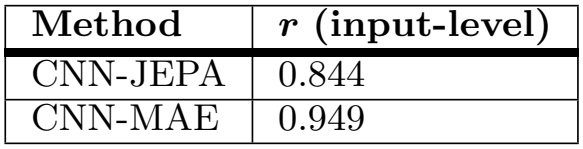
Pearson correlation between representation drift and accuracy degradation.

**Fig 8.**
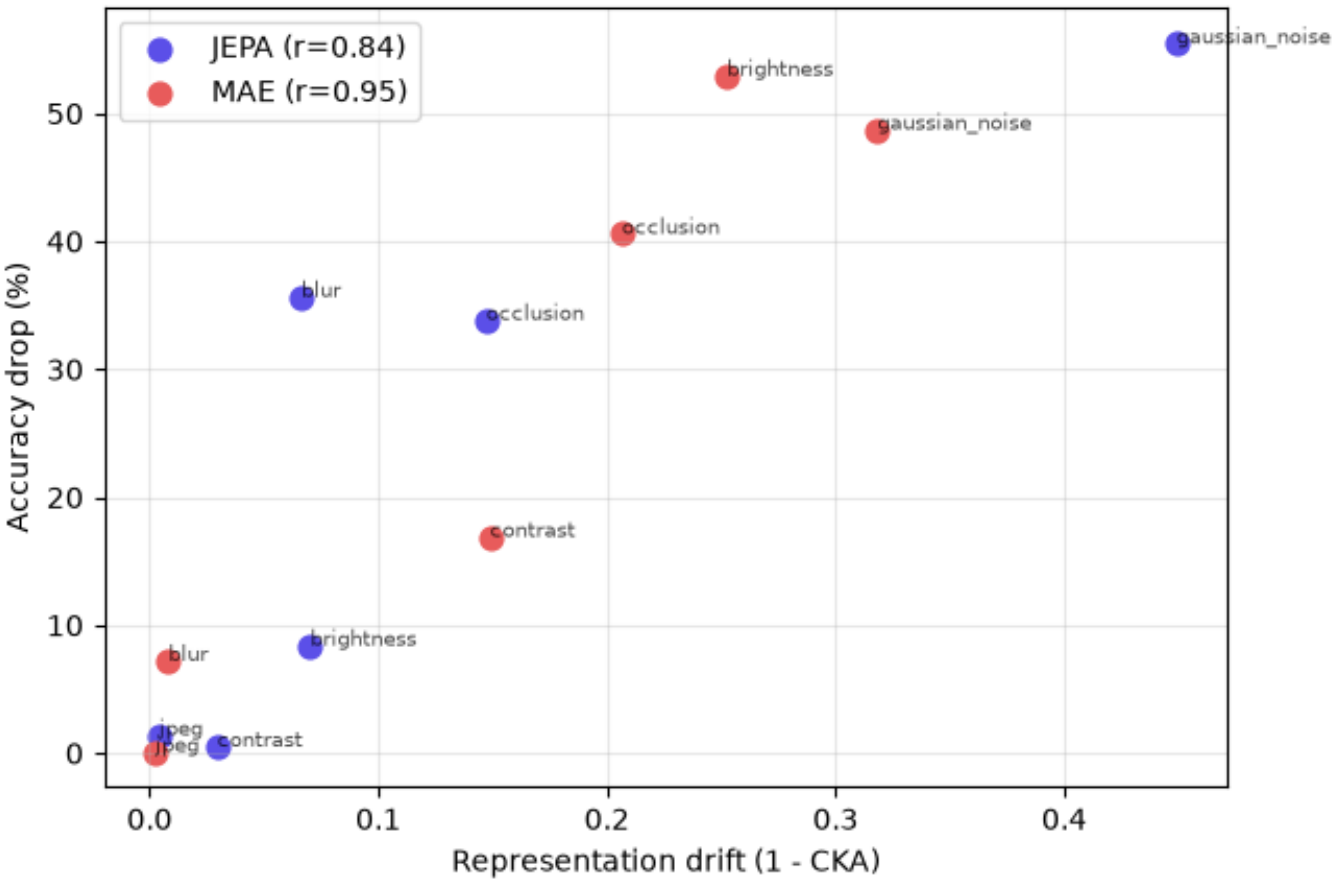
Drift vs. accuracy. Scatter plots of representation drift vs. accuracy drop, with per-point input-perturbation labels and fitted correlation, for CNN-JEPA and CNN-MAE.

## Discussion

This study evaluated the transferability and robustness of representations learned by CNN-JEPA on four-class chest X-ray classification, using a CNN-MAE baseline with an identical encoder, masking scheme, and optimisation settings so that the pretraining objective is the only experimental variable. Under a frozen-backbone linear probe, CNN-JEPA reached 87.89% test accuracy (macro-F1 0.885) compared with 82.16% (macro-F1 0.835) for CNN-MAE, a gap of 5.73 points, and was ahead of CNN-MAE on every class (S2 Table), most notably COVID-19 (F1 0.880 vs. 0.807). This is consistent with the view that predicting representations in latent space encourages the encoder to retain high-level, semantically oriented structure rather than pixel-level detail [7, 8], and it extends earlier accuracy-focused medical SSL studies [10, 11] to a latent-predictive objective on chest radiographs.

Under input-level perturbations, CNN-JEPA retained higher accuracy than CNN-MAE for brightness, contrast, and occlusion at every severity tested, and for JPEG compression at Q = 80 and Q = 40. A plausible reading is that a latent-predictive objective, which is not trained to reproduce pixel intensities [6, 7], yields features that are comparatively insensitive to global intensity changes, partial occlusion, and moderate compression. Two families do not follow this pattern. For Gaussian blur, the two encoders are comparable at kernel size 3 (80.3% vs. 80.0%), but CNN-JEPA degrades much faster at kernel sizes 7 and 11 (52.2% and 26.9% vs. 75.0% and 70.0%). For Gaussian noise, both encoders degrade sharply and the ordering reverses with severity: CNN-MAE is more accurate at *σ* = 0.05 (55.7% vs. 29.1%), whereas CNN-JEPA is more accurate at *σ* = 0.20 (48.9% vs. 21.5%). Because CNN-JEPA’s accuracy under noise does not decrease monotonically with *σ* (29.1%, 32.4%, 48.9%), and both encoders remain far below their clean accuracy at every noise level, this apparent advantage at high severity should be interpreted with caution rather than as evidence of noise robustness. The embedding analysis offers a possible explanation for the different behaviour under noise (Fig 7). Under perturbation, CNN-JEPA embeddings appear to move away from the clean representation space and become concentrated in a region where the class separation is less evident. CNN-MAE embeddings, however, have a much more subtle transition where some of the original class clustering persists.

The fact that degradation takes place differently in both cases likely provides an explanation for the finding that representation drift 1 − CKA is a better predictor of accuracy reduction in CNN-MAE (*r* = 0.949) than in CNN-JEPA (*r* = 0.844). It can be seen that a single global similarity score can reflect a linear degradation much better than a discontinuous degradation, while JEPA outliers like blur and occlusion result in significant loss of accuracy. This indicates that CKA can under- or over-estimate the functional impact of a corruption on predictive, semantically oriented representations [13]. More generally, the results show that accuracy, global representation similarity, and local neighbourhood structure can diverge across perturbations, which supports evaluating representations with robustness- and similarity-based measures in addition to clean-set accuracy [12, 13].

The masking-ratio sweep further shows that CNN-JEPA’s downstream accuracy is much less sensitive to the pretraining masking ratio (87.10–87.89%) than CNN-MAE’s, whose accuracy falls monotonically from 83.08% to 79.93% as more of the image is hidden. This difference can be explained by the increasing difficulty of pixel reconstruction under heavier occlusion, whereas latent-space prediction of a compact representation appears comparatively less sensitive to the amount of withheld context. This observation also aligns with earlier findings that the effect of masking in convolutional networks depends on the backbone architecture and masking strategy. [14].

This study was designed as a focused, controlled investigation of CNN-JEPA on chest radiographs, using the COVID-19 Radiography Database, a single compact convolutional encoder, and one stratified data split so that the pretraining objective remained the only experimental variable against the CNN-MAE baseline. Representation quality was assessed under a frozen-backbone linear-probing protocol, the masking-ratio sweep was exploratory, and the representation–accuracy correlations, computed across six perturbation families, are best read as descriptive indicators of association. Future work will extend the evaluation to additional datasets, imaging scanners, and backbone architectures, and will examine end-to-end fine-tuning. Masking-ratio selection on the validation split with repeated seeds would further strengthen the reported estimates, and the distinct behaviour of CNN-JEPA under Gaussian blur and high-severity noise warrants targeted investigation.

In summary, CNN-JEPA pretrained on unlabeled chest X-rays yields representations that transfer better than those of an architecturally matched reconstruction-based baseline under a frozen-backbone linear probe (87.89% test accuracy and macro-F1 0.885, vs. 82.16% and 0.835). Its representations are more robust to brightness, contrast, occlusion, and moderate JPEG compression, but not to Gaussian blur or low-severity Gaussian noise. The CKA-based analysis shows a positive relationship between representation drift and the loss in classification accuracy for both pretraining approaches. This relationship is more consistent for CNN-MAE than for CNN-JEPA. Overall, the results suggest that latent-space predictive pretraining can be useful to learn chest radiograph representations without requiring annotations during pretraining. On the other hand, it is evident from the results obtained that the global similarity metrics alone may not suffice to completely characterize the effects of perturbation on the predictive representations. This is another area where further research may be undertaken.

## Data Availability

The COVID-19 Radiography Database used in this study is available at https://drive.google.com/drive/folders/1f7rGWE6zguCLVPxzbtqHw_QTB3yh7p4i?usp=drive_link. The source code developed for the CNN-JEPA implementation and experimental evaluation is available at https://drive.google.com/drive/folders/19_ZLD7qZo6srBCg3GOvQyw71Q8CyKFd8?usp=drive_link.

## Supporting information

### S1 Text. Pretraining methodology

Equation-level details of the class weights, context and target encoders, predictor, mask token, masking strategy, and the CNN-JEPA and CNN-MAE objectives.

1. **Class weights**. The class weight of class *c* is *w*_*c*_ = *N/*(*Kn*_*c*_), where *N* = 21,165 is the total number of images in the dataset, *K* is the number of classes, and *n*_*c*_ is the number of images in class *c* (1.463 COVID, 0.880 Lung Opacity, 0.519 Normal, 3.934 Viral Pneumonia).
2. **Encoders**. The context encoder *f*_*θ*_ (masked input; sparse) and the target encoder *f*_*θ′*_ (unmasked input; ordinary convolutions) are architecturally identical and identically initialised, with parameters *θ* and *θ*^′^ respectively. The context encoder is updated by gradient descent; the target receives no gradient and follows it by an exponential moving average (EMA),

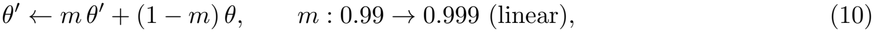

where *m* is the momentum coefficient, linearly increased from 0.99 to 0.999 during training. This asymmetry serves to avoid collapse to a constant output since the target evolves slowly and smoothly rather than being trained to agree with the context encoder. CNN-MAE needs only a single encoder, identical to the CNN-JEPA context encoder. The backbone has five stages of two residual ConvBlocks each (ten in total); a ConvBlock has two 3 × 3 convolutions with Batch Normalisation, ReLU after the first convolution and after the residual addition, and a shortcut that is an identity or, when resolution or channels change, a 1 × 1 convolution plus Batch Normalisation. Resolution falls from 224 × 224 to 7× 7 while channels rise 1 →32 → 64 →128 →256 →512, giving a (*B*, 512, 7, 7) feature map, where *B* is the batch size (11,179,008 parameters). In the sparse encoder, after every block *l* the binary mask is upsampled (nearest neighbour) to that layer’s resolution, giving *M* ^(*l*)^, and multiplied into the activations, 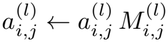, where 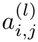 is the activation of layer *l* at spatial position (*i, j*) and 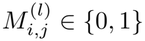 is the corresponding mask value, so masked locations stays zeroed at every block output; a plain copy of the encoder serves as target encoder and for all downstream and robustness evaluation.
3. **Predictor**. The predictor *g*_*ϕ*_, with parameters *ϕ*, works only in feature space (never on pixels), mapping the mask-token-filled context map 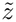 to a prediction of the target features at hidden locations:

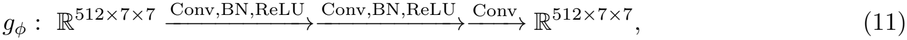

i.e. three 3 × 3 convolutions (512 → 512, same padding, stride 1). The last is left unnormalised and unactivated so that the prediction 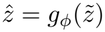 can be *l*_2_-normalised and compared with the normalised target features *z*^tgt^ = *f*_*θ′*_ (*x*), obtained by passing the unmasked image *x* through the target encoder, without an output-range constraint. Standard (non-separable) convolutions are used, unlike the depthwise-separable predictor of the base CNN-JEPA [8]., because the encoder is a compact CNN rather than a ResNet-50. The predictor is trained only through ℒ_recon_ jointly with the context encoder and mask token, and is discarded after pretraining.
4. **Mask token**. The sparse encoder leaves hidden locations at exactly zero, so a single learnable mask token *t* ∈ ℝ^512^ (shared across images and locations; *t* ∼ N (0, 0.02^2^)) fills them:

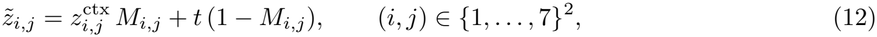

where *z*^ctx^ = *f*_*θ*_(*x*) ∈ ℝ^512×7×7^ is the context feature map, *M* ∈ {0, 1}^7×7^ is the binary mask (*M*_*i,j*_ = 0 hidden, *M*_*i,j*_ = 1 visible), and 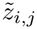 is the resulting 512-d vector at position (*i, j*). This allows the predictor or decoder to work with a consistent, trainable placeholder instead of an all-zero feature representation. The placeholder is learned jointly with the encoder and predictor in CNN-JEPA, or with the encoder and decoder in CNN-MAE. Each method uses a separate instance of the token.
5. **Masking strategy and ratio**. One contiguous block per image is hidden (*M*∈ {0, 1} ^7×7^, *M* = 0 hidden) at a random position, with height *h* and width *w* drawn independently and uniformly from a set of allowed sizes that defines the masking ratio: {3, 4} cells for the 25.6% setting, {4, 5} cells for the 41.9% setting (the default used throughout the study), and *h* = *w* = 5 for the 51.0% setting. Contiguous blocks force inference, over a region instead of filling in from nearby pixels. The ratio must keep context for accurate prediction while still making the task challenging [7]; ViT-based JEPAs use ratios but masked CNNs show that the best ratio depends on the backbone and the strategy used [14], hence the sweep over 25.6%, 41.9%, and 51.0% (Table 3).
6. **JEPA and MAE objectives**. The JEPA loss *L*_recon_ (Eq. 1) is calculated on *l*_2_-normalized vectors such that the objective is a measure of similarity and not magnitude. Here Ω_*h*_ is the set of hidden positions on the 7 ×7 feature map, *p* = (*i, j*) ∈ Ω_*h*_ indexes one hidden position, 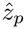 and 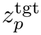 are the predicted and target 512-d feature vectors at *p*, and *D* = 512 is the embedding dimension. The variance term is *L*_var_ = ReLU (1 − std_batch_(*z*^tgt^)), where std_batch_ is the average standard deviation of each target dimension over the mini-batch, and the total loss is *L*_JEPA_ = *L*_recon_ + *λ*_var_*L*_var_ with weight *λ*_var_ = 0.02. Since *L*_var_ is computed on target features that receive no gradient, it contributes no gradient to any parameter and serves only as a monitor. Gradients from *L*_recon_ reach the context encoder, mask token, and predictor only. CNN-MAE fills the map as 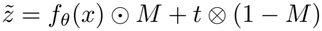, where ⊙ is element-wise multiplication and ⊗ broadcasts the token *t* over all 7 × 7 positions; it then decodes with a decoder *h*_*ψ*_ (parameters *ψ*; five transposed-convolution stages 512 → 256 → 128 → 64 → 32 → 32, each with BN and ReLU, then a 3 × 3 sigmoid convolution) to the reconstruction 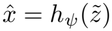, and minimises Eq. 2 over the masked pixels Ω_*c*_ (the latent mask upsampled to image resolution), where *x*_*p*_ and 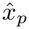 are the original and reconstructed values of pixel *p* ∈ Ω_*c*_. CNN-MAE uses no EMA target and no variance term.

**S1 Fig.**
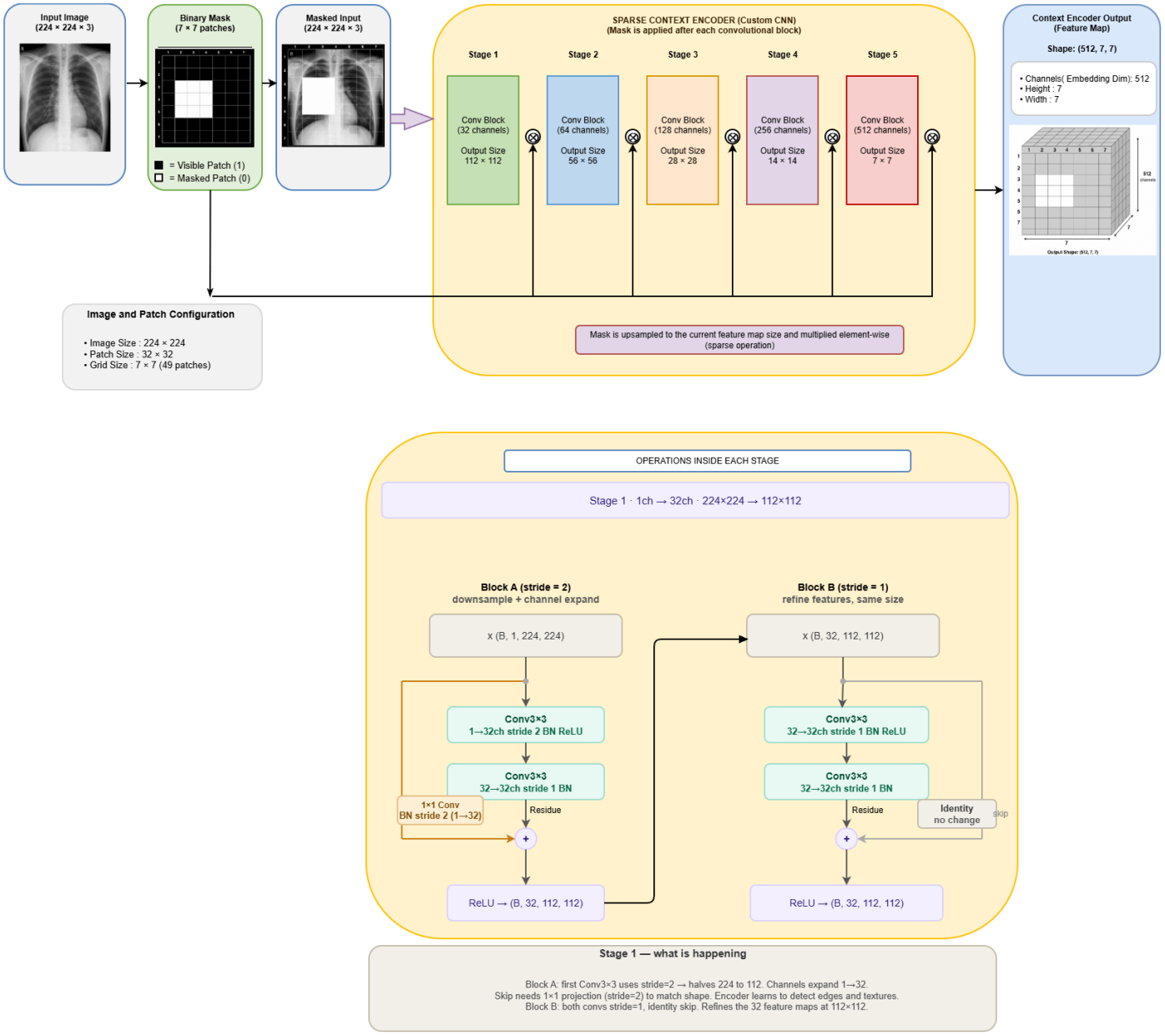
Sparse context encoder workflow.

**S1 Table.** Key experimental parameters. Hyperparameters used throughout pretraining, linear probing, and robustness/representation analyses.

| **Parameter** | **Value** |
|---|---|
| Input image resolution | 224 × 224 pixels |
| CNN base channels | 32 |
| Encoder output feature map | 7 × 7 × 512 |
| Embedding dimension | 512 |
| Mask block size | Random 4–5 × 4–5 grid cells |
| Pretraining epochs | 50 |
| Linear probing epochs | 30 |
| Pretraining batch size | 32 |
| Linear probing batch size | 32 |
| Pretraining optimizer | AdamW |
| Pretraining learning rate | 3 × 10<sup>−4</sup> |
| Linear probing learning rate | 1 × 10<sup>−3</sup> |
| Pretraining weight decay | 0.005 |
| Linear probing weight decay | 1 × 10<sup>−4</sup> |
| Gradient clipping | 0.3 |
| Variance loss weight (monitoring only) | 0.02 |
| EMA momentum | 0.99 → 0.999 |
| Transfer protocol | Frozen encoder (linear probe) |
| Input perturbation families | Gaussian noise, blur, brightness, contrast, occlusion, JPEG compression |
| Representation metrics | Linear CKA, cosine similarity, *k*-NN overlap, effective rank |
| Correlation metric | Pearson correlation coefficient (*r*) |
| t-SNE perplexity | 30 |
| t-SNE iterations | 1000 |
| Neighbourhood overlap (*k*) | 10 |

**S2 Table.** Per-class test-set performance on the clean test set without perturbation. Precision (Prec.), recall (Rec.), and F1 (in parentheses) for each class.

| **Class** | **CNN-JEPA** |  | **CNN-MAE** |  |
|  | **Prec.** | **Rec. (F1)** | **Prec.** | **Rec. (F1)** |
|---|---|---|---|---|
| COVID | 0.838 | 0.926 (0.880) | 0.748 | 0.877 (0.807) |
| Lung Opacity | 0.839 | 0.859 (0.849) | 0.780 | 0.795 (0.788) |
| Normal | 0.921 | 0.863 (0.891) | 0.877 | 0.797 (0.835) |
| Viral Pneumonia | 0.882 | 0.961 (0.920) | 0.853 | 0.975 (0.910) |
| Macro avg | 0.870 | 0.902 (0.885) | 0.815 | 0.861 (0.835) |
| Weighted avg | 0.881 | 0.879 (0.879) | 0.826 | 0.822 (0.822) |

**S3 Table.** Representation-analysis metrics at representative input-perturbation severity. CKA, mean cosine similarity, effective-rank delta, and *k*-nearest-neighbour overlap between clean and perturbed embeddings for both methods across all six perturbation families.

| **Perturbation** | **CKA** | **Mean Cos.** | **Δ** erank | **Nbhd. overlap** |
|---|---|---|---|---|
| *CNN-JEPA* |  |  |  |  |
| Gaussian noise | 0.5509 | 0.6164 | +26.84 | 0.3028 |
| Gaussian blur | 0.9337 | 0.9380 | −1.21 | 0.6933 |
| Brightness | 0.9298 | 0.9384 | +5.57 | 0.6704 |
| Contrast | 0.9705 | 0.9748 | +4.72 | 0.7815 |
| Occlusion | 0.8528 | 0.9054 | −19.90 | 0.3045 |
| JPEG | 0.9959 | 0.9975 | −0.85 | 0.8795 |
| *CNN-MAE* |  |  |  |  |
| Gaussian noise | 0.6817 | 0.7602 | +8.54 | 0.4040 |
| Gaussian blur | 0.9918 | 0.9879 | −0.38 | 0.7695 |
| Brightness | 0.7475 | 0.7203 | +9.15 | 0.4645 |
| Contrast | 0.8512 | 0.9014 | +5.71 | 0.5890 |
| Occlusion | 0.7935 | 0.8383 | −23.63 | 0.2079 |
| JPEG | 0.9976 | 0.9973 | +0.24 | 0.8790 |

